# Artificial light from windows alters moth behaviour, with harmful effects reduced by curtains

**DOI:** 10.64898/2026.12.14.773905

**Authors:** Clemency K. Little, Kevin J. Gaston, Jolyon Troscianko

## Abstract

Artificial light at night (ALAN) causes harmful flight-to-light behaviour in moths, with other responses increasingly recognised, such as erratic flight and inactivity. These impacts have predominantly been determined for point-sources, such as street-lights. Domestic gardens provide valuable habitat for insects, but are often subject to light spilling from windows, a major source of ALAN that is qualitatively distinct from street-lights, being horizontally propagated, with a wide visual angle. Remarkably little is known about how ALAN from windows affects moth behaviour and ecology, or what benefits mitigation – such as use of curtains – might bring. Using a field-based experiment on naturally occurring assemblages of wild moths, we demonstrate that translucent curtains are sufficient to reduce the incidence of phototaxis and erratic flight of moths, while only blackout curtains credibly reduced light-induced inactivity. Further analysis suggests that light-induced inactivity is driven by mechanisms associated with diel movement patterns that, combined with the comparatively high incidence of harmful behaviours in moths, suggest ALAN from windows could be linked to moth population declines. This highlights the importance of effective public outreach and policy in encouraging use of curtains, with an emphasis on blackout curtains, to aid conservation of night-active fauna.

## Introduction

Since the 19^th^ century, decreases in the financial and energetic costs have led to a huge increase in the use of artificial light at night (ALAN) [1]. A global citizen science study estimated that, on average, the nighttime sky grew 9.6% brighter across populated areas every year between 2011 and 2022 [2], and ALAN has dramatically changed the nighttime environment in a manner with no evolutionary precedent, interfering with indicators of time and season [3]. This has had a broad range of effects across taxa: extending plant growth seasons and impacting animal behaviour, reproduction, physiology, movement, predation and community structure [4,5]. Moths (Lepidoptera) are critically important ecosystem players, acting as pollinators as adults, and food sources and primary consumers as larvae; the abundance of larger species has declined in Britain by 33% since 1970 [6,7]. Most commonly nocturnal, they are well known for their altered behaviour around artificial light. Yet, how and why moths respond to different types of ALAN, and how this has contributed to population declines, is still poorly understood [8].

Phototaxis – flight-to-light – is the best-studied response of moths to ALAN and can lead to mortality through exhaustion and increased predation [9–11]. What drives this behaviour is still being unpicked; current explanations include interference with lunar and stellar navigation systems and a dorsal light response for maintaining up-down orientation [8,12–14]. Evidence suggests a dose-dependent response, with brighter, colder (shorter-wavelength) light inducing greater attraction [15–18]. However, long-standing hypotheses that phototaxis causes declines in moth abundance by creating population sinks at light sources, drawing in moths from unlit areas, are unlikely. Light traps typically emit much brighter, shorter wavelength light than conventional sources [19], and moths have not been found to be attracted to traps at distances greater than 30m, and often not greater than 10m [8,10,19]. Moreover, experiments on phototaxis have often used captive moths of single species [14], despite evidence for significant taxonomic variation in responses [19,20]. Others have used wild moths that have themselves first been caught using light traps [17,21]. This not only introduces a bias towards light-attracted moths, but light-trapping, even hours before testing, can lead to altered responses to ALAN [15,22].

To determine the impacts of exposure to bright, pulsed ALAN, simulating vehicle headlights, Fabusova *et al*. (2024) pioneered an alternative approach, using wild moths captured at night using butterfly nets under red light, to which they are less sensitive [21,23]. This work highlighted the incidence of different behavioural responses, such as characteristic ‘erratic flight’ (flying in tight, poorly controlled circles), which was as frequent as phototaxis. Moths’ pupillary response to light takes much longer than that of humans – up to 30 minutes in some species [18,24–26].

The authors proposed a ‘blinded-by-light’ hypothesis whereby, upon exposure to bright ALAN, moths are temporarily blinded while their eyes adjust. This may make them more vulnerable to predation and occupy valuable time during their limited activity window which would otherwise be filled with feeding and reproductive behaviour. While erratic flight appears to be dose-dependent, the threshold at which it is induced has been identified as between 3 and 30 lx [15].

There is also evidence that ALAN inhibits moth activity, including flight, feeding, mate attraction and copulation [15,22,27–29]. This would likely gradually drive population declines in areas under persistent ALAN without immigration from dark ‘source’ populations. Most nocturnal moths become active at light levels below 1 lx, with new evidence on multiple taxa indicating that activity is somewhat inhibited at just 0.1 lx [22,30,31]. 0.1 lx is roughly the level of light emitted by a bright full moon [32]. This suggests that activity inhibition may be regulated by mechanisms associated with diel patterns, with nocturnal moths interpreting ALAN as an indicator of daytime or bright moonlight, when they would usually hide and rest to avoid predation. We refer to this as the ‘nocturnal response’ hypothesis. Alternatively, the ‘blinded-by-light’ hypothesis may also apply to inactivity, with moths resuming normal activity levels after a pupillary adjustment period [8].

The majority of observational and experimental research into the ecological impacts of ALAN has used bright point light sources, and often simulated or real streetlights. In the real world, moths will encounter many other major sources of ALAN, such as light spill from the windows of buildings, a major source of light pollution and a contributor to skyglow in both built-up and remote areas [2,33]. This creates low levels of diffuse light propagated horizontally at a wide visual angle, but, to our knowledge, its ecological impacts have passed virtually unstudied. This is particularly significant because light spill from windows accounts for the vast majority of ALAN in a valuable, but often ignored, habitat – domestic gardens. In England, private domestic gardens account for 4.9% of land use, covering a greater area than all National Nature Reserves combined [34–36], and provide refugia for threatened and endangered species compared to the agriculture-dominated countryside [37–41,41]. Lastly, light spill from windows has a simple, cheap and accessible mitigation measure – curtains – which could be implemented through public outreach, guidance and policy. Although they have been recommended to reduce light pollution [42,43], the effectiveness of different types of curtain at reducing the detrimental impacts of ALAN has remained unexplored.

This study used a field-based experiment to investigate the behavioural response of nocturnal moths to exposure to low-intensity, wide-angle, horizontal light spill from windows with and without curtains – both translucent and blackout. The experiment was conducted in a garden setting with naturally occurring species assemblages and accounted for environmental factors. From observations of moths at lit windows, we predict some phototaxis, decreasing from open to translucent to blackout curtains. Since light intensity is very low, we predict a low level of erratic flight, and for this to decrease with increasing curtain cover at a yet unknown threshold. If the ‘blinded-by-light’ hypothesis applies to inactivity, we expect this to occur at similar levels to erratic flight, and for inactive moths to enter erratic flight when induced. On the other hand, the ‘nocturnal response’ hypothesis would predict that inactive moths would not enter erratic flight.

## Methods

Moths were caught from the wild from an hour after sunset in June to August 2026 on private land near Mabe Burnthouse, Cornwall, UK. The site consists of bracken-dominated, acidic scrubland and woodland with no artificial light sources visible within 1km. Species of Sphingidae and Noctuidae that have been studied are mostly insensitive to long, red wavelengths of light (>620nm), so moths were caught locally with a butterfly net under a red LED headtorch (Petzl Actik Core) to prevent light adjustment [20,21,44]. Captured moths were stored individually in a small, clear, plastic pot for at most one hour in a dark canvas bag before release. This method prevented a sampling bias towards light-attracted moths.

Moths were identified to species level when captured and were then exposed to the experimental window, 1.2m away, for ten seconds in their pot before the lid was opened. Each moth was given 120 seconds to take flight. If they remained inactive until the end of this period, they were induced into flight by gently touching the abdomen. The red headtorch was kept on during testing so direction and type of flight could be observed. The response of each moth was recorded for a 120 second test period, as well as the responses of those which had remained inactive and had been induced to fly. Six behavioural responses were distinguished, following [16]: flight up (*negative geotaxis*), down (*positive geotaxis*), away from the light (*negative phototaxis*), flight-to-light (*positive phototaxis*), erratic flight and remaining still (*inactivity*). Data were also collected on temperature, humidity, wind speed and moon illumination and phase.

The experimental window was illuminated from inside with two 470 lm, 50/60 Hz LED bulbs and a string of 160 3V LED fairy lights, simulating a dimly lit domestic window. Three lighting treatments were used: open curtains, a translucent (partial-blackout) curtain, and a blackout blind. Irradiance at the release site was 0.80 lx when the curtains were open, 0.25 lx with translucent curtains and 0.0043 lx with blackout curtains, measured with an OSpRad [45]. This appeared as a dim level of light, simulating the lower end of light spill typical in domestic gardens.

Data were analysed in R (Version 2026.07.1+147, [46]). Each behavioural response was modelled as a binary response using Bayesian generalised linear mixed-effects models with a Bernoulli error distribution and logit link function [47]. This allowed use of weakly informative priors to handle zero values for some treatment-response combinations, keeping estimates towards realistic bounds, since frequentist models were unable to converge. Over 90% of moths either took flight within forty seconds of release or stayed inactive for the full 120 second test period, so activity was analysed as a binary response, as opposed to latency to take flight. Upwards flight and flight away from the lit window were grouped as a single binary variable as they are the two responses which suggest a continuance of normal activity and are unlikely to have negative fitness consequences [8]. Continuous variables were scaled to have a mean of zero and a standard deviation of one. Family and species were included as nested random effects to identify at which level most baseline variation occurred. Models were fitted using Hamiltonian Monte Carlo (NUTS) with 4 chains of 4000 iterations [48]. Convergence was successfully achieved for all parameters 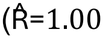, Bulk ESS>1,900). A LOO function was used to compare and refine models [49]. Caterpillar plots were generated to identify species and families driving taxonomic variation. Credible importance was accepted at 95%.

## Results

Two hundred and fifty-two moths were caught and released in June, July and August 2026 (curtains open *n*=81; translucent *n*=90; blackout *n*=81). This included 66 species from 48 genera, 21 subfamilies and seven families (Crambidae *n*=15, Erebidae *n*=20, Geometridae *n*=135, Noctuidae *n*=71, Oecophoridae *n*=1, Tortricidae *n*=4, Ypsolophidae *n*=6). The most common species caught and tested were the small fan-footed wave (*Idaea biselata, n*=28), the July highflier (*Hydriomena furcata, n*=25) and the large yellow underwing (*Noctua pronuba, n*=20). 165 moths flew directly up or away from the light – the most frequent response – and 48 did not take flight during the two-minute test period (Figure 1). Complete estimates for all models may be found in the supplementary material (Tables S2–S8).

**Figure 1:**
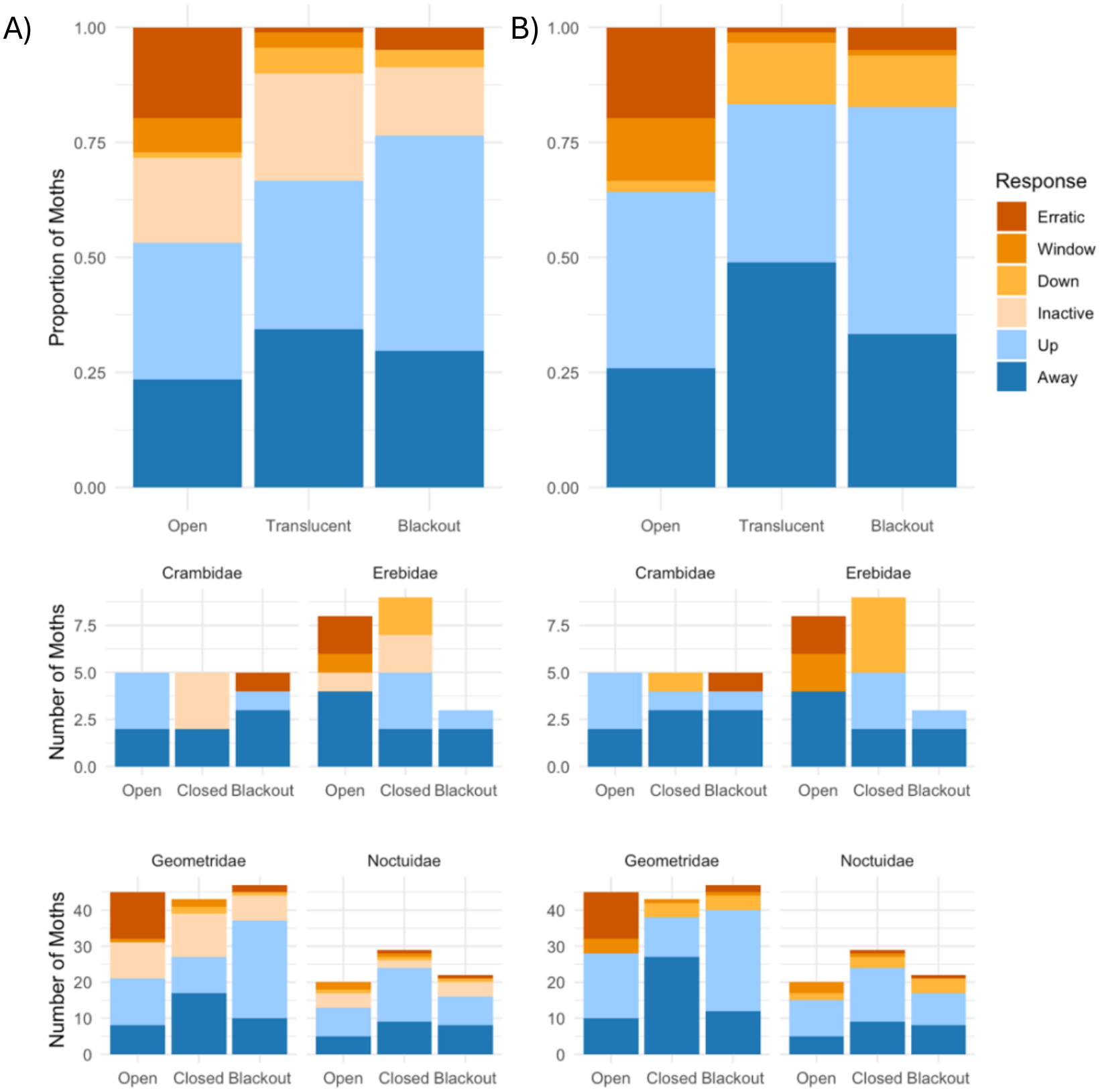
Responses of wild-caught moths released in front of a lit window with different curtain treatments for all moths and the four families most represented. A) Response recorded within two minutes of being released. B) Type of flight recorded, including that of moths which were inactive for the first two minutes and then induced into flight. Responses are grouped by colour into those expected to have negative fitness consequences (orange) and those not (blue; Boyes et al. 2021).

Compared to open curtains, translucent curtains were credibly associated with a 95% decreased probability of erratic flight and, when including the flight of induced moths, an 86% decrease in phototaxis. Flight up and away from the lit window credibly increased by at least 60% with translucent curtains both during the 120 second test period and when including induced moths. There was strong evidence that blackout curtains were associated with an increased probability of activity compared to both open and translucent curtains, though broad credible intervals make these increases difficult to quantify. Compared to open curtains, blackout curtains were also credibly associated with a similar increase in flight up and away from the light to translucent curtains, as well as decreased phototaxis. However, a broad credible interval approaching zero means the effect on phototaxis when considering flight in the two-minute test period may be marginal (Table 1). No curtain treatment credibly predicted downwards flight.

**Table 1:** Curtain treatments and credibly important environmental fixed effects from binomial Bayesian mixed models of moth responses to a lit window with different curtain treatments with estimates, converted odds ratios and their respective credible intervals (CrI). Responses are classed as either ‘voluntary’, which considers the response within the two-minute test period, or as ‘including induced’, which considers responses of moths which took flight during the test period, and the type of flight taken by moths which were inactive and then induced into flight at the end of the 120 second test period. The continuous variables temperature, humidity and wind speed were scaled, and estimates represent the change expected when increasing by one standard deviation.

| ***Response*** | **Response type** | **Fixed effect** | **Estimate with 95% CrI** | **Odds ratio with 95% CrI** |
|---|---|---|---|---|
| ***Erratic*** | Voluntary | Curtains<sub>open-translucent</sub> | **–3.08** [–4.93, –1.46] | **0.05** [0.01, 0.23] |
| ***Erratic*** | Voluntary | Curtains<sub>open-blackout</sub> | **–1.65** [–3.01, –0.36] | **0.19** [0.05, 0.70] |
| ***Erratic*** | Voluntary | Temperature | **0.87** [0.06, 1.72] | **2.39** [1.06, 5.58] |
| ***Phototaxis*** | Voluntary | Curtains<sub>open-blackout</sub> | **–2.37** [–5.04, –0.01] | **0.09** [0.01, 0.99] |
| ***Phototaxis*** | Including induced | Curtains<sub>open-translucent</sub> | **–1.99** [–4.00, –0.18] | **0.14** [0.02, 0.84] |
| ***Phototaxis*** | Including induced | Curtains<sub>open-blackout</sub> | **–2.39** [–4.51, –0.49] | **0.09** [0.01, 0.61] |
| ***Activity*** | – | Curtains<sub>open-blackout</sub> | **1.44** [0.29, 2.65] | **4.22** [1.34, 14.15] |
| ***Activity*** | – | Curtains<sub>translucent-blackout</sub> | **1.29** [0.25, 2.40] | **3.63** [1.28, 11.02] |
| ***Activity*** | – | Rain | **–2.48** [–4.37, –0.56] | **0.08** [0.01, 0.57] |
| ***Activity*** | – | Moon<sub>waxing</sub> | **–1.74** [–3.06, –0.49] | **0.18** [0.05, 0.61] |
| ***Activity*** | – | Temperature:humidity | **–0.96** [–1.66, –0.31] | **0.38** [0.19, 0.73] |
| ***Down*** | Voluntary | Temperature | **1.10** [0.02, 2.35] | **3.00** [1.02, 10.49] |
| ***Down*** | Including induced | Temperature | **1.27** [0.57, 2.09] | **3.56** [1.77, 8.08] |
| ***Up and away*** | Voluntary | Curtains<sub>open-translucent</sub> | **1.31** [0.49, 2.22] | **3.71** [1.63, 9.21] |
| ***Up and away*** | Voluntary | Curtains<sub>open-blackout</sub> | **1.93** [1.06, 2.87] | **6.89** [2.89, 17.64] |
| ***Up and away*** | Voluntary | Temperature | **–0.93** [–1.42, –0.47] | **0.39** [0.24, 0.63] |
| ***Up and away*** | Voluntary | Temperature:humidity | **–0.63** [–1.18, –0.10] | **0.53** [0.31, 0.90] |
| ***Up and away*** | Including induced | Curtains<sub>open-translucent</sub> | **1.73** [0.76, 2.77] | **5.64** [2.14, 15.96] |
| ***Up and away*** | Including induced | Curtains<sub>open-blackout</sub> | **1.50** [0.61, 2.45] | **4.48** [1.84, 11.59] |
| ***Up and away*** | Including induced | Temperature | **–0.86** [–1.39, –0.36] | **0.42** [0.26, 0.70] |
| ***Up and away*** | Including induced | Wind speed | **0.45** [0.03, 0.90] | **1.57** [1.03, 2.46] |

There was strong evidence that temperature was associated with an increased probability of erratic and downwards flight (when including induced moths), and a decreased likelihood of flight up and away. Although a credible interval approaching zero means the effect of temperature on erratic flight may be marginal. When interacting with humidity, temperature was credibly associated with increased activity and a further decrease in flight up and away during the two-minute test period. There was strong evidence of a positive relationship between wind speed and flight up and away when including induced moths, though this effect size may have been negligible. Both moon phase and precipitation credibly predicted activity levels, which were lower during rainfall and a waxing moon. There was no evidence of a relationship between moon illumination and any behavioural response.

We found evidence of taxonomic differences for all behavioural responses, but very broad credible intervals make these difficult to quantify. Credible intervals for the effect of moth family were consistently very close to zero (<0.05), so there is a chance that this effect may have been marginal. Contrastingly, there was evidence of strong baseline differences (lower 95% CrI ≥ 0.1) among moth species for every behavioural response except for erratic flight (Table 2).

**Table 2:** Species-level differences as a random effect from binomial Bayesian mixed models of moth behavioural responses to a lit window with different curtain treatments with estimates and their respective credible intervals (CrI). Responses are classed as either ‘voluntary’, which considered the response within the two-minute test period, or as ‘including induced’, which considers response of moths which took flight during the test period, and the type of flight taken by moths which were inactive and then induced into flight at the end of the 120 second test period.

| **Response** | **Response type** | **Estimate** | **Lower<br>95% CrI** | **Upper<br>95% CrI** |
|---|---|---|---|---|
| Erratic flight | Voluntary | 0.70 | 0.03 | 2.19 |
| Phototaxis | Voluntary | 0.87 | 0.11 | 3.44 |
| Phototaxis | Including induced | 1.96 | 0.42 | 3.94 |
| Activity | – | 1.34 | 0.49 | 2.49 |
| Positive geotaxis | Voluntary | 2.47 | 0.23 | 5.26 |
| Positive geotaxis | Including induced | 1.16 | 0.05 | 2.80 |
| Up and away | Voluntary | 0.79 | 0.10 | 1.57 |
| Up and away | Including induced | 0.95 | 0.10 | 1.97 |

## Discussion

This study caught 66 species of wild, nocturnal moths and found strong evidence that both blackout and translucent curtains were associated with a much lower probability of both erratic flight and phototaxis, with no credible difference between the two curtain types. Only blackout curtains reduced the probability of inactivity during the 120 second test period, with no credible difference in activity between open and translucent curtains. This is consistent with existing literature showing that moth activity is suppressed at very low light levels of 1 lx [22] and 3 lx [15]; however, we demonstrate harmful effects at substantially lower levels of 0.25 and 0.8 lx. It indicates that while translucent curtains may filter sufficient light to reduce temporary blindness and disorientation in moths, indicated by erratic flight and phototaxis [8,15,16], they do not protect moths from light-induced reductions in activity.

None of the 48 moths which were inactive for the test period entered erratic flight when induced. This supports the ‘nocturnal response’ hypothesis for ALAN-induced inactivity of moths, with ALAN interfering with diel patterns, rather than temporary blindness during light adjustment. This also concurs with the very low light levels at which moth activity has been found to be suppressed in other studies [22,30,31]. This is concerning from a conservation perspective, as it indicates that activity may not increase to normal levels after an adjustment period. Future studies could confirm this through extended observation of moth activity under different lighting conditions. Controlled experiments could also investigate whether erratic flight, too, stops after a period of adjustment, and whether it is followed by normal or by reduced activity.

The findings presented above may be limited by several factors concerning the moths’ adjustment to light when they were tested. The release site was rural, with no direct light sources visible other than the test window, which is not representative of many suburban domestic garden habitats in the UK [34,35], but may better represent rural and protected areas. Moths were also stored in their pots in a dark cloth bag for up to an hour before testing and only given ten seconds to adjust before release [24]. Furthermore, observationally, some moths appeared able to see the red headtorch and sometimes flew into it during collection. According to the ‘blinded-by-light’ hypothesis, though, these three factors may result in an overestimation of erratic flight; as it was, erratic flight was observed less than half as much as inactivity.

Future studies may minimise this effect by storing caught moths under natural lighting conditions until release. Netting under red light is certainly less impactful than capture using bright white and UV-rich light traps [15,21,22], and we would conclude that it remains the preferred trapping method for ALAN experiments.

Several environmental factors were also credibly associated with moth responses to ALAN. Activity decreased with the presence of precipitation, consistent with common knowledge from moth trapping [50]. A waxing moon was associated with at least a two-fold decrease in activity, though moon illumination did not credibly predict any response. Air temperature was associated with an increase in erratic flight and in total likely-harmful behaviour. Furthermore, activity increased with increasing temperature at lower humidities and decreased with increasing temperature at higher humidities (Figure 2). This study was conducted near temperate rainforest, and relative humidity was consistently very high, ranging from 78% to 98%. At the lower end of this range, temperature predicted activity as expected for ectotherms. At higher humidities, it is possible that, with low evapotranspiration, the metabolic cost of thermoregulation suppressed activity at high temperatures.

We found evidence for taxonomic differences in all responses recorded, with among-species variance consistently higher than that among families (Figure 1). However, we found that the intercept of no family was credibly different to the mean for any. Nor was any species credibly different to their family’s mean, with the exception of *P. chlorosata* in phototaxis and *H. furcata* in inactivity (95% CrI). Both of these species were relatively well represented (*n*=13 and *n*=25, respectively). However, only seven species of the total 66 had *n* ≥ 10. Likewise, while Geometridae and Noctuidae were well-represented, all other families had *n* ≤ 20. It is likely that this poor representation of many taxa obscured the drivers of inter-taxonomic variation. While the method presented above is highly useful for assessing the response of natural assemblages of moths as a whole, studies wishing to identify taxonomic differences would be advised to focus sampling onto a few species from several families.

Our study demonstrates the sensitivity of nocturnal moth behaviour to low levels of horizontally propagated ALAN, providing evidence for the mechanism behind ALAN-induced inactivity. A credible impact on moth activity was found at very low light levels – 0.25 and 0.8 lx – a quarter of the intensity previously known to be associated with harmful effects. This is concerning from a conservation perspective due to the ubiquity of ALAN and sky glow across inhabited areas and increases near protected areas and within biodiversity hotspots [51]. Light-induced inactivity may lead to local population declines long-term [8], and the ubiquity of low-level ALAN points to a mechanism by which ALAN may lead to population declines in nocturnal moths. The low frequency at which we observed phototaxis, rarely studied alongside other responses, may explain the past difficulty to link it to population declines. However, it is encouraging that the evidence presented here indicates an ameliorative effect of blackout curtains and, to a lesser extent, translucent curtains. It would be valuable if environmental campaigns, regulations and guidance are put in place to increase the use of blackout curtains to mitigate light spill, incentivised by increasing awareness on their economic, insulating properties and nocturnal nature connection schemes.

## Supporting information

Electronic Supplementary Material

