## Supplementary material for "Artificial light from windows alters moth behaviour, with harmful effects reduced by curtains": Electronic Supplementary Material

#### Complete species list

**Table S1:** The species captured and used for the study and their counts.

| Common name | Family | Subfamily | Genus | Species | Count |
|---:|---|---|---|---|---:|
| Agapeta Hamana | Tortricidae | Tortricinae | *Agapeta* | *hamana* | 1 |
| Angle Shades | Noctuidae | Xyleninae | *Phlogophora* | *meticulosa* | 10 |
| Brimstone | Geometridae | Ennominae | *Opisthograptis* | *luteolata* | 6 |
| Brown House Moth | Oecophoridae | Oecophorinae | *Hofmannophilia* | *pseudospretella* | 1 |
| Brown Silver-line | Geometridae | Ennominae | *Petrophora* | *chlorosata* | 13 |
| Buff Footman | Erebidae | Arctiinae | *Eilema* | *depressa* | 4 |
| Clay | Noctuidae | Hadeninae | *Mythimna* | *ferrago* | 2 |
| Clouded Silver | Geometridae | Ennominae | *Lomographa* | *temerata* | 1 |
| Common Emerald | Geometridae | Geometrinae | *Hemithea* | *aestivaria* | 1 |
| Common Footman | Erebidae | Arctiinae | *Eilema* | *lurideola* | 1 |
| Common Wainscot | Noctuidae | Hadeninae | *Mythimna* | *pallens* | 4 |
| Common Wave | Geometridae | Ennominae | *Cabera* | *exanthemata* | 18 |
| Common White Wave | Geometridae | Ennominae | *Cabera* | *pusaria* | 1 |
| Dark Arches | Noctuidae | Xyleninae | *Apamea* | *monoglypha* | 1 |
| Dark Sword-grass | Noctuidae | Noctuinae | *Agrotis* | *ipsilon* | 1 |
| Dingy Footman | Erebidae | Arctiinae | *Eilema* | *griseola* | 1 |
| Double Lobed | Noctuidae | Xyleninae | *Lateroligia* | *ophiogramma* | 1 |
| Double Square-spot | Noctuidae | Noctuinae | *Xestia* | *triangulum* | 1 |
| Double-striped Pug | Geometridae | Larentiinae | *Gymnoscelis* | *rufifasciata* | 1 |
| Fan-foot | Erebidae | Herminiinae | *Herminia* | *tarsipennalis* | 1 |
| Flame Shoulder | Noctuidae | Noctuinae | *Ochropleura* | *plecta* | 1 |
| Foxglove Pug | Geometridae | Larentiinae | *Eupithecia* | *pulchellata* | 1 |
| Garden Pebble | Crambidae | Glaphyriinae | *Evergestis* | *forficalis* | 1 |
| Garden Rose Tortrix | Tortricidae | Tortricinae | *Acleris* | *variegana* | 2 |
| Green Carpet | Geometridae | Larentiinae | *Colostygia* | *pectinataria* | 11 |
| Grey Chi | Noctuidae | Xyleninae | *Antitype* | *chi* | 1 |
| Heart And Dart | Noctuidae | Noctuinae | *Agrotis* | *exclamationis* | 3 |
| Hebrew Character | Noctuidae | Hadeninae | *Orthosia* | *gothica* | 3 |
| July Highflyer | Geometridae | Larentiinae | *Hydriomena* | *furcata* | 25 |
| July Highflyer | Geometridae | Sterrhinae | *Idaea* | *biselata* | 1 |
| Lace Border | Geometridae | Sterrhinae | *Scopula* | *ornata* | 1 |
| Large Yellow Underwing | Noctuidae | Noctuinae | *Noctua* | *pronuba* | 20 |

| Common name | Family | Subfamily | Genus | Species | Count |
|---:|---|---|---|---|---:|
| Lesser Yellow Underwing | Noctuidae | Noctuinae | *Noctua* | *comes* | 1 |
| Light Emerald | Geometridae | Ennominae | *Campaea* | *margaritaria* | 2 |
| Little Grey | Crambidae | Scopariinae | *Eudonia* | *lacustrata* | 4 |
| Magpie | Geometridae | Ennominae | *Abraxas* | *grossulariata* | 6 |
| Mullein Wave | Geometridae | Sterrhinae | *Scopula* | *marginepunctata* | 1 |
| Pale Straw Pearl | Crambidae | Spilomelinae | *Udea* | *lutealis* | 1 |
| Plain Golden Y | Noctuidae | Plusiinae | *Autographa* | *jota* | 2 |
| Poplar Grey | Noctuidae | Acronictinae | *Subacronicta* | *megacephala* | 1 |
| Riband Wave | Geometridae | Sterrhinae | *Idaea* | *aversata* | 2 |
| Rivulet | Geometridae | Larentiinae | *Perizoma* | *affinitata* | 1 |
| Rose Tortrix | Tortricidae | Tortricinae | *Archips* | *rosana* | 1 |
| Rush Veneer | Crambidae | Spilomelinae | *Nomphila* | *noctuella* | 1 |
| Rusty Dot Pearl | Crambidae | Spilomelinae | *Udea* | *ferrugalis* | 7 |
| Satin Wave | Geometridae | Sterrhinae | *Idaea* | *subsericeata* | 5 |
| Setaceous Hebrew Character | Noctuidae | Noctuinae | *Xestia* | *c-nigrum* | 1 |
| Sharp-angled Peacock | Geometridae | Ennominae | *Macaria* | *alternata* | 4 |
| Silver Y | Noctuidae | Plusiinae | *Autographa* | *gamma* | 6 |
| Small Fan-foot | Erebidae | Herminiinae | *Herminia* | *grisealis* | 5 |
| Small Fan-footed Wave | Geometridae | Sterrhinae | *Idaea* | *biselata* | 27 |
| Small Grass Emerald | Geometridae | Geometrinae | *Chlorissa* | *viridata* | 2 |
| Small Magpie | Crambidae | Pyraustinae | *Anania* | *hortulata* | 1 |
| Small Rivulet | Geometridae | Larentiinae | *Perizoma* | *alchemillata* | 2 |
| Small Square-spot | Noctuidae | Noctuinae | *Diarsia* | *rubi* | 1 |
| Smoky Wainscot | Noctuidae | Hadeninae | *Mythimna* | *impura* | 1 |
| Sqaure-spot Rustic | Noctuidae | Noctuinae | *Xestia* | *xanthographa* | 1 |
| Straw Dot | Erebidae | Rivulinae | *Rivula* | *sericealis* | 2 |
| The Crescent | Noctuidae | Xyleninae | *Helotropha* | *leucostigma* | 1 |
| The Herald | Erebidae | Scoliopteryginae | *Scoliopteryx* | *libatrix* | 1 |
| The Snout | Erebidae | Hypeninae | *Hypena* | *proboscidalis* | 4 |
| The Uncertain | Noctuidae | Xyleninae | *Hoplodrina* | *octogenaria* | 2 |
| Turnip | Noctuidae | Noctuinae | *Agrotis* | *segetum* | 6 |
| V-Pug | Geometridae | Larentiinae | *Chloroclystis* | *v-ata* | 2 |
| White Ermine | Erebidae | Arctiinae | *Spilosoma* | *lubricipeda* | 1 |
| White-pinion Spotted | Geometridae | Ennominae | *Lomographa* | *bimaculata* | 1 |
| Ypsolopha mucronella | Ypsolophidae | Ypsolophinae | *Ypsolopha* | *mucronella* | 6 |

### Summary of environmental variables

Air temperatures were all suitable for activity, ranging from 12ºc to 22ºc with a mean of 16.3ºc. Relative humidity was consistently high, ranging from 78% to 98% with a mean of 85.2%. Both moon phases were well-represented ($n_{waxing}=141; n_{waning}=111$) and illumination ranged from 6% to 100% with negative skew. Wind speed ranged from 1 to 26 kilometres per hour with a mean of 11.1 kilometres per hour.

### Model outputs and graphical representations

The output of a series of Bayesian mixed models and graphical representations of the impact of credibly important variables are presented below. All models used a Bernoulli error distribution with a logit link function. Continuous variables were scaled to have means of zero and standard deviations of one. The intercept represents conditions of open curtains, a waning moon, no rain and mean temperature, humidity, wind speed and moon illumination as and when each of these parameters are included. A second model was run for each response to compare translucent and blackout curtains, and this estimate is also presented. Species and family were modelled as nested random effects. Models were refined and selected using a LOO function. All models successfully converged for all parameters ($\widehat{\text{R}} = 1.00, \text{Bulk ESS} > 1{,}800$).

#### Erratic flight

**Table S2:** Estimates, estimated error and 95% credible intervals (CrI) for the random and fixed effects of a Bayesian mixed model predicting erratic flight in front of a lit window with different curtain treatments within two minutes of release. For a detailed description, see the top of this section.

| *Effect type* | Parameter | Estimate | Estimated error | Lower 95% CrI | Upper 95% CrI |
|---|---|---|---|---|---|
| *Fixed* | Intercept | -1.12 | 0.70 | -2.56 | 0.17 |
| *Fixed* | Curtains $_{\text{open-translucent}}$ | -3.08 | 0.88 | -4.93 | -1.46 |
| *Fixed* | Curtains $_{\text{open-blackout}}$ | -1.65 | 0.65 | -3.01 | -0.36 |
| *Fixed* | Curtains $_{\text{translucent-blackout}}$ | 1.00 | 0.87 | -0.69 | 2.73 |
| *Fixed* | Raining $_{\text{yes}}$ | -2.10 | 1.36 | -5.03 | 0.35 |
| *Fixed* | Wind speed | -0.52 | 0.37 | -1.28 | 0.17 |
| *Fixed* | Humidity | -0.08 | 0.39 | -0.86 | 0.69 |
| *Fixed* | Temperature | 0.87 | 0.41 | 0.06 | 1.72 |
| *Fixed* | Moon phase $_{\text{waxing}}$ | -1.32 | 0.88 | -3.01 | 0.48 |
| *Random* | Family: sd (intercept) | 0.50 | 0.45 | 0.01 | 1.71 |
| *Random* | Species: sd (intercept) | 0.70 | 0.58 | 0.03 | 2.19 |

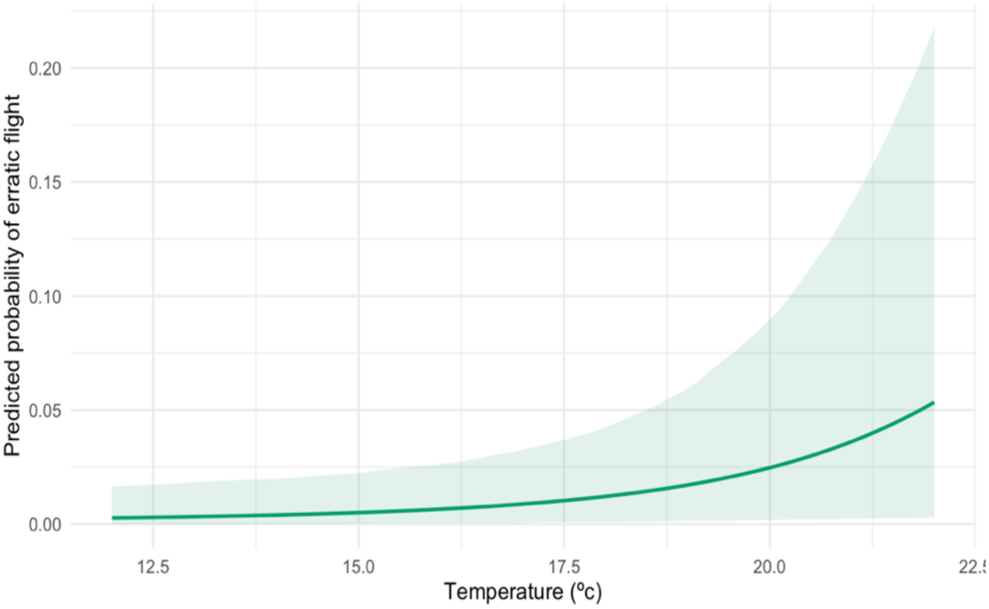


***Figure S1:*** *The predicted probability of erratic flight in response to a lit window as temperature increases within the first two minutes of release. Predictions were drawn from a Bayesian mixed model, with curtains set as translucent, the moon waning, no rain, and wind speed and humidity at their means. Shaded areas represent 95% credible intervals.*

#### Phototaxis

**Table S2:** Estimates, estimated error and 95% credible intervals (CrI) for the random and fixed effects of a Bayesian mixed model predicting phototaxis to a lit window with different curtain treatments within two minutes of release. For a detailed description, see the top of this section.

| Effect type | Parameter | Estimate | Estimated error | Lower 95% CrI | Upper 95% CrI |
|---|---|---|---|---|---|
| Fixed | Intercept | -4.07 | 1.17 | -6.78 | -2.17 |
| Fixed | Curtains $_{\text{open-translucent}}$ | -0.33 | 0.92 | -2.15 | 1.47 |
| Fixed | Curtains $_{\text{open-blackout}}$ | -2.37 | 1.29 | -5.04 | -0.01 |
| Fixed | Curtains $_{\text{translucent-blackout}}$ | -1.99 | 1.32 | -4.76 | 0.36 |
| Fixed | Wind speed | -0.71 | 0.52 | -1.82 | 0.24 |
| Fixed | Temperature | -0.07 | 0.51 | -1.09 | 0.93 |
| Random | Family: sd (intercept) | 0.97 | 0.61 | 0.02 | 2.29 |
| Random | Species: sd (intercept) | 1.59 | 0.87 | 0.11 | 3.44 |

**Table S3:** Estimates, estimated error and 95% credible intervals (CrI) for the random and fixed effects of a Bayesian mixed model predicting phototaxis to a lit window with different curtain treatments when including the flight response of moths which had remained inactive. For a detailed description, see the top of this section.

| Effect type | Parameter | Estimate | Estimated error | Lower 95% CrI | Upper 95% CrI |
|---|---|---|---|---|---|

| | | | | | |
|---|---|---|---|---|---|
| Fixed | Intercept | -3.93 | 1.20 | -6.52 | -1.85 |
| Fixed | Curtains $_{\text{open-translucent}}$ | -1.99 | 0.94 | -4.00 | -0.18 |
| Fixed | Curtains $_{\text{open-blackout}}$ | -2.39 | 1.05 | -4.51 | -0.49 |
| Fixed | Curtains $_{\text{translucent-blackout}}$ | -0.73 | 1.14 | -3.00 | 1.48 |
| Fixed | Wind speed | 0.01 | 0.39 | -0.77 | 0.75 |
| Fixed | Humidity | -0.16 | 0.36 | -0.88 | 0.53 |
| Fixed | Temperature | -0.32 | 0.57 | -1.42 | 0.81 |
| Fixed | Moon illumination | 0.62 | 0.82 | -0.94 | 2.30 |
| Fixed | Moon phase $_{\text{waxing}}$ | 0.88 | 1.08 | -1.22 | 3.00 |
| Fixed | Moon illumination: Moon phase $_{\text{waxing}}$ | -0.94 | 0.91 | -1.22 | 0.79 |
| Random | Family: sd (intercept) | 0.67 | 0.62 | 0.02 | 2.34 |
| Random | Species: sd (intercept) | 1.96 | 0.88 | 0.42 | 3.94 |

#### Activity

**Table S4:** Estimates, estimated error and 95% credible intervals (CrI) for the random and fixed effects of a Bayesian mixed model predicting activity to a lit window with different curtain treatments. Activity is defined as taking flight within two minutes of release. For a detailed description, see the top of this section.

| Effect type | Parameter | Estimate | Estimated error | Lower 95% CrI | Upper 95% CrI |
|---|---|---|---|---|---|
| Fixed | Intercept | -2.53 | 0.72 | -3.97 | -1.17 |
| Fixed | Curtains $_{\text{open-translucent}}$ | -0.06 | 0.54 | 1.12 | 0.99 |
| Fixed | Curtains $_{\text{open-blackout}}$ | 1.44 | 0.60 | 0.29 | 2.65 |
| Fixed | Curtains $_{\text{translucent-blackout}}$ | 1.29 | 0.55 | 0.25 | 2.40 |
| Fixed | Raining $_{\text{yes}}$ | -2.48 | 0.96 | -4.37 | -0.56 |
| Fixed | Wind speed | -0.09 | 0.26 | -0.58 | 0.41 |
| Fixed | Humidity | -0.28 | 0.24 | -0.75 | 0.17 |
| Fixed | Temperature | 0.45 | 0.35 | -0.22 | 1.15 |
| Fixed | Moon illumination | 0.22 | 0.26 | -0.29 | 0.73 |
| Fixed | Moon phase $_{\text{waxing}}$ | -1.74 | 0.67 | -3.06 | -0.49 |
| Fixed | Humidity: temperature | -0.96 | 0.34 | -1.66 | -0.31 |
| Random | Family: sd (intercept) | 0.49 | 0.46 | 0.02 | 1.65 |
| Random | Species: sd (intercept) | 1.34 | 0.49 | 0.49 | 2.42 |

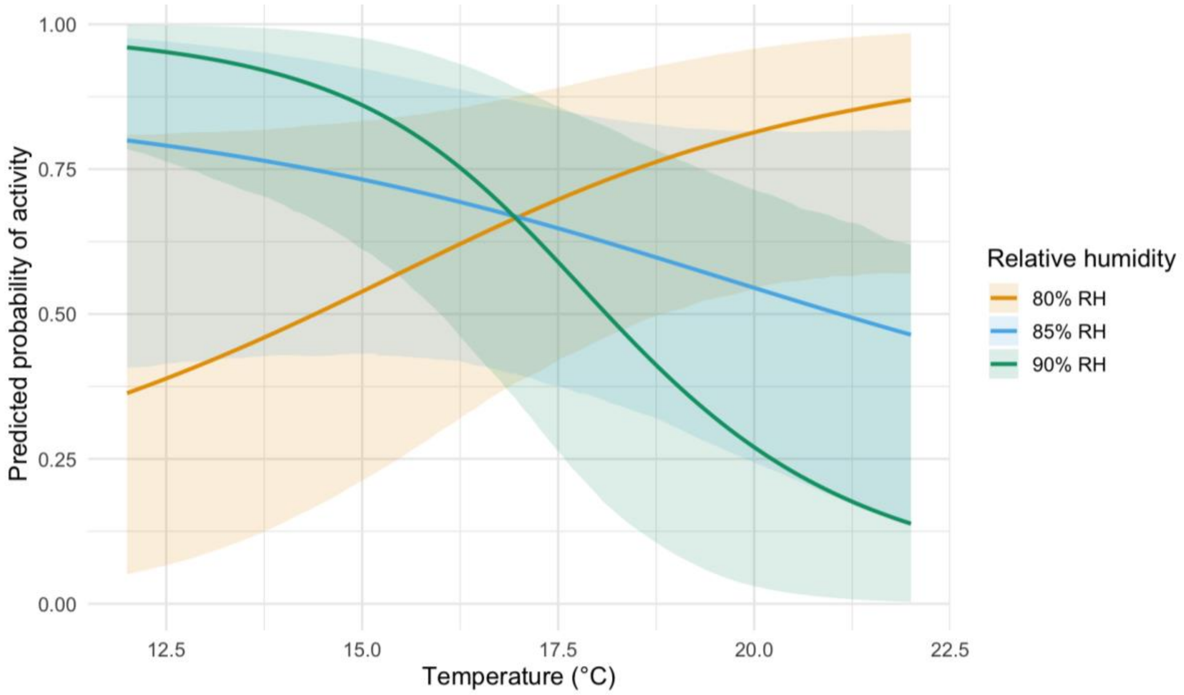



***Figure S2:*** *The predicted probability of nocturnal moth activity, defined by taking flight within two minutes of release, by temperature and three humidity values. Predictions were drawn from a Bayesian mixed model, with curtains set as translucent, no rain, a waning moon, and wind speed and moon illumination at their means (6.9 mph; 67.6%). Shaded areas represent 95% credible intervals.*

#### Positive geotaxis

**Table S5:** Estimates, estimated error and 95% credible intervals (CrI) for the random and fixed effects of a Bayesian mixed model predicting positive geotaxis (downwards flight), in response to a lit window with different curtain treatments, within two minutes of release. For a detailed description, see the top of this section.

| Effect type | Parameter | Estimate | Estimated error | Lower 95% CrI | Upper 95% CrI |
| --- | --- | --- | --- | --- | --- |
| Fixed | Intercept | -6.26 | 1.79 | -10.27 | -3.41 |
| Fixed | $\text{Curtains}_{\text{open-translucent}}$ | 0.97 | 1.05 | -1.02 | 3.12 |
| Fixed | $\text{Curtains}_{\text{open-blackout}}$ | 0.89 | 1.12 | -1.25 | 3.17 |
| Fixed | $\text{Curtains}_{\text{translucent-blackout}}$ | 0.11 | 0.97 | -1.83 | 2.11 |
| Fixed | $\text{Raining}_{\text{yes}}$ | -1.88 | 1.52 | -5.04 | 0.96 |
| Fixed | Wind speed | 0.33 | 0.60 | -0.79 | 1.58 |
| Fixed | Humidity | -0.36 | 0.61 | -1.65 | 0.77 |
| Fixed | Temperature | 1.10 | 0.60 | 0.02 | 2.35 |
| Random | Family: sd (intercept) | 0.65 | 0.64 | 0.02 | 2.35 |
| Random | Species: sd (intercept) | 2.47 | 1.31 | 0.23 | 5.26 |

**Table S6:** Estimates, estimated error and 95% credible intervals (CrI) for the random and fixed effects of a Bayesian mixed model predicting positive geotaxis (downwards flight), in response to a lit window with different curtain treatments, including the flight of moths which remained inactive for two minutes. For a detailed description, see the top of this section.

| Effect type | Parameter | Estimate | Estimated error | Lower 95% CrI | Upper 95% CrI |
|---|---|---|---|---|---|
| Fixed | Intercept | -3.91 | 0.91 | -5.91 | -2.36 |
| Fixed | $\text{Curtains}_{\text{open-translucent}}$ | 0.99 | 0.77 | -0.46 | 2.57 |
| Fixed | $\text{Curtains}_{\text{open-blackout}}$ | 1.25 | 0.82 | -0.26 | 2.96 |
| Fixed | $\text{Curtains}_{\text{translucent-blackout}}$ | 0.32 | 0.61 | -0.86 | 1.52 |
| Fixed | $\text{Raining}_{\text{yes}}$ | -1.80 | 1.12 | -4.12 | 0.24 |
| Fixed | Wind speed | -0.09 | 0.33 | -0.74 | 0.55 |
| Fixed | Humidity | -0.08 | 0.32 | -0.73 | 0.53 |
| Fixed | Temperature | 1.27 | 0.40 | 0.57 | 2.09 |
| Random | Family: sd (intercept) | 0.46 | 0.42 | 0.02 | 1.62 |
| Random | Species: sd (intercept) | 1.16 | 0.75 | 0.05 | 2.80 |

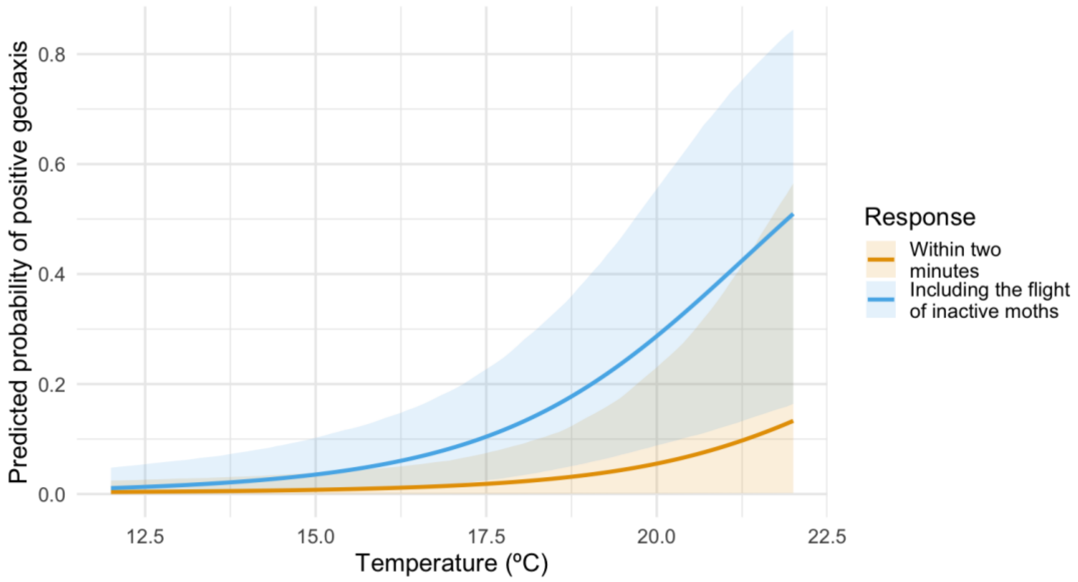


***Figure S3:*** *The predicted probability of positive geotaxis (downwards flight) in response to a lit window both within two minutes of release or when including the flight of moths which were inactive for the first two minutes after release. Predictions were drawn from a Bayesian mixed model, with curtains set as translucent, no rain, and wind speed and humidity at their means. Shaded areas represent 95% credible intervals.*

#### Up or away

**Table S7:** Estimates, estimated error and 95% credible intervals (CrI) for the random and fixed effects of a Bayesian mixed model predicting flight up or away in response to a lit window with different curtain treatments, within two minutes of release. For a detailed description, see the top of this section.

| Effect type | Parameter | Estimate | Estimated error | Lower 95% CrI | Upper 95% CrI |
|---|---|---|---|---|---|
| Fixed | Intercept | -0.49 | 0.50 | -1.63 | 0.36 |
| Fixed | $\text{Curtains}_{\text{open-translucent}}$ | 1.31 | 0.44 | 0.49 | 2.22 |

| | | | | | |
|---|---|---|---|---|---|
| Fixed | Curtains $_{\text{open-blackout}}$ | 1.93 | 0.44 | 1.06 | 2.87 |
| Fixed | Curtains $_{\text{translucent-blackout}}$ | 0.62 | 0.40 | -0.17 | 1.41 |
| Fixed | Raining $_{\text{yes}}$ | -1.24 | 0.77 | -2.73 | 0.28 |
| Fixed | Wind speed | 0.32 | 0.20 | -0.06 | 0.71 |
| Fixed | Humidity | 0.28 | 0.18 | -0.06 | 0.64 |
| Fixed | Temperature | -0.93 | 0.24 | -1.42 | -0.47 |
| Fixed | Temperature: humidity | -0.63 | 0.27 | -1.18 | -0.10 |
| Random | Family: sd (intercept) | 0.59 | 0.48 | 0.02 | 1.84 |
| Random | Species: sd (intercept) | 0.79 | 0.37 | 0.10 | 1.57 |

**Table S8:** Estimates, estimated error and 95% credible intervals (CrI) for the random and fixed effects of a Bayesian mixed model predicting flight up or away in response to a lit window with different curtain treatments, including the flight of moths which remained inactive for two minutes. For a detailed description, see the top of this section.

| Effect type | Parameter | Estimate | Estimated error | Lower 95% CrI | Upper 95% CrI |
|---|---|---|---|---|---|
| Fixed | Intercept | 0.27 | 0.43 | -0.59 | 1.09 |
| Fixed | Curtains $_{\text{open-translucent}}$ | 1.73 | 0.51 | 0.76 | 2.77 |
| Fixed | Curtains $_{\text{open-blackout}}$ | 1.50 | 0.46 | 0.61 | 2.45 |
| Fixed | Curtains $_{\text{translucent-blackout}}$ | -0.12 | 0.48 | -1.08 | 0.81 |
| Fixed | Raining $_{\text{yes}}$ | -0.46 | 0.89 | -2.13 | 1.34 |
| Fixed | Wind speed | 0.45 | 0.22 | 0.03 | 0.90 |
| Fixed | Humidity | 0.08 | 0.20 | -0.32 | 0.48 |
| Fixed | Temperature | -0.86 | 0.27 | -1.39 | -0.36 |
| Fixed | Temperature: humidity | -0.52 | 0.29 | -1.09 | 0.04 |
| Random | Family: sd (intercept) | 0.36 | 0.35 | 0.01 | 1.31 |
| Random | Species: sd (intercept) | 0.95 | 0.48 | 0.10 | 1.97 |

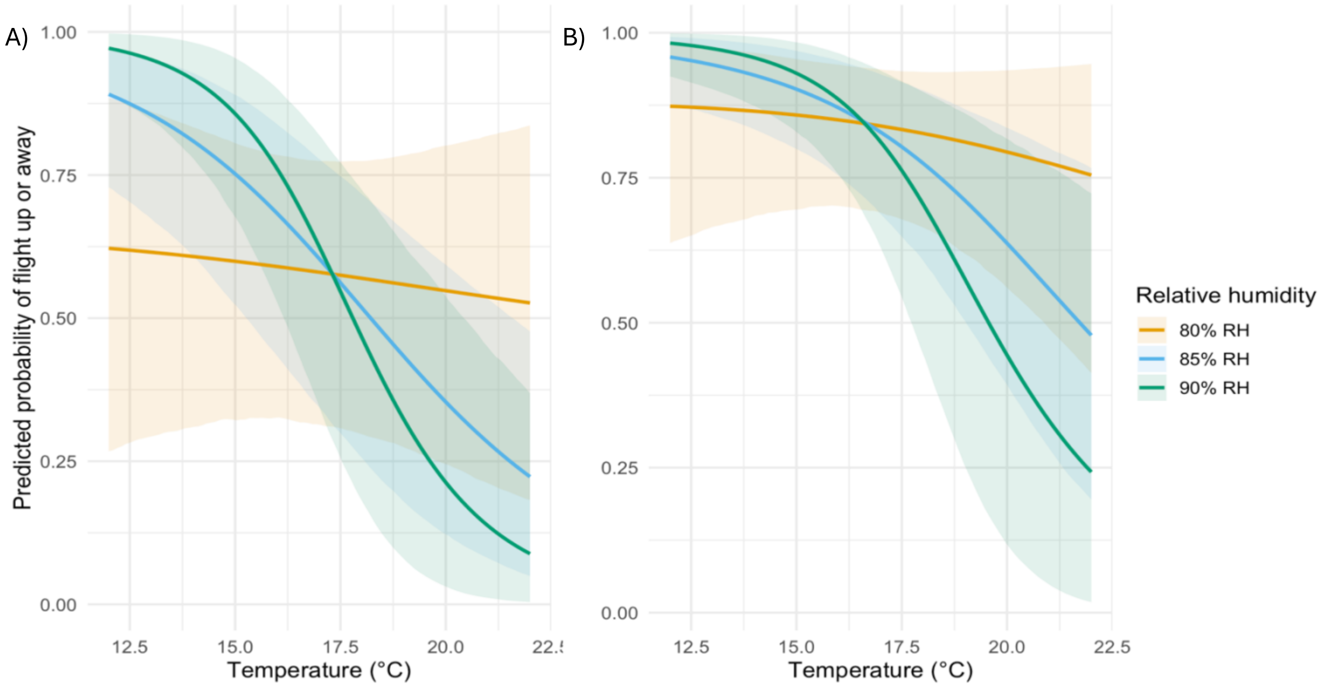


***Figure S4:*** *The predicted probability of nocturnal moth flight up or away from a lit window by temperature and three humidity values **A)** within two minutes of release or **B)** when including the flight of moths which were inactive for the first two minutes after release. Predictions were drawn from a Bayesian mixed model, with curtains set as translucent, no rain, and wind speed at its mean. Shaded areas represent 95% credible intervals.*

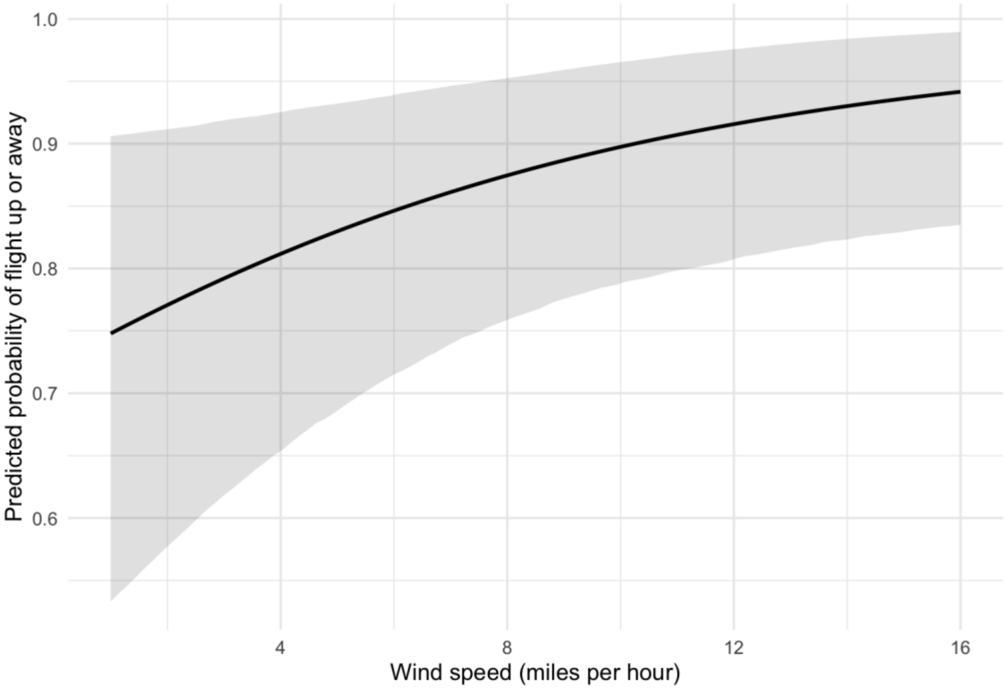


***Figure S5:*** *The predicted probability of nocturnal moth flight up or away from a lit window as wind speed increases when including the flight of moths which were inactive for the first two minutes after release. Predictions were drawn from a Bayesian mixed model, with curtains*

*set as translucent, no rain, and wind speed and humidity at their means. Shaded areas represent 95% credible intervals.*

#### Species-level variation

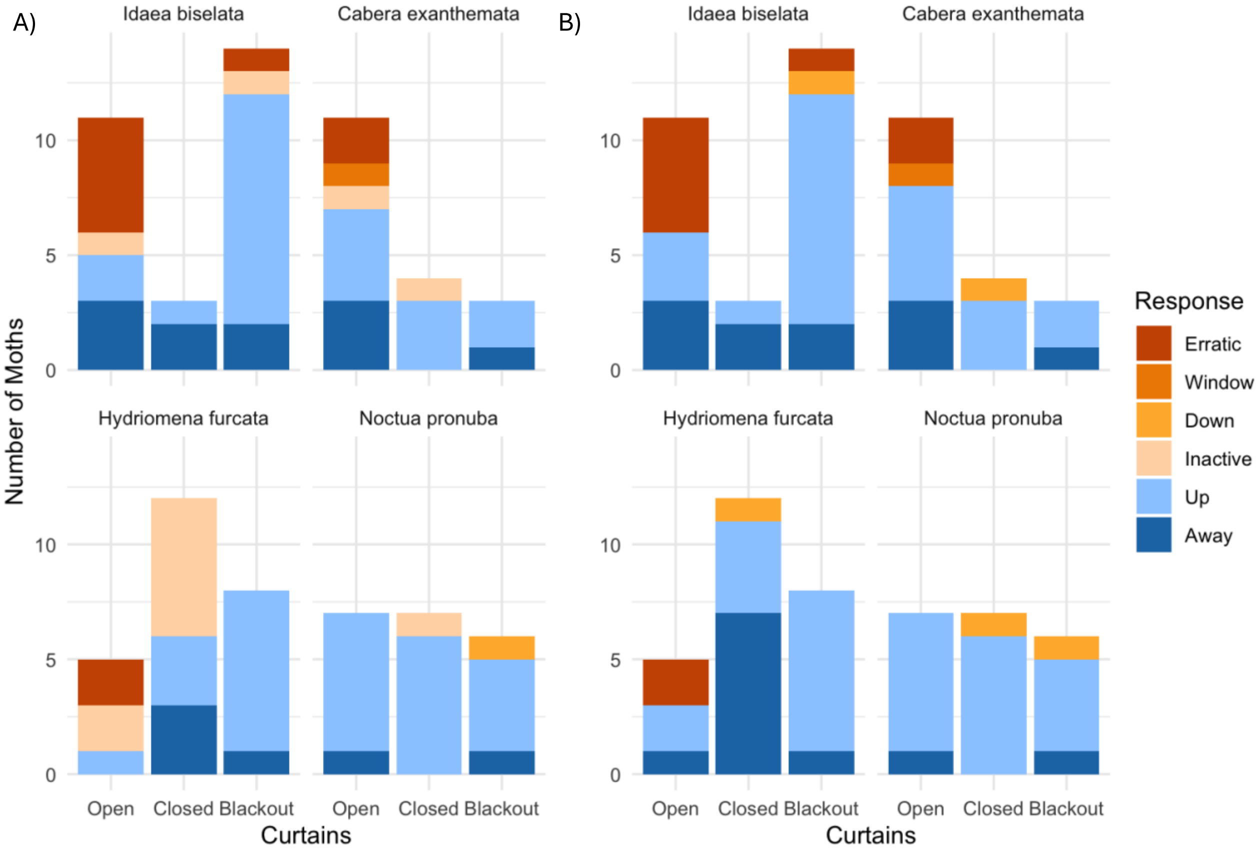



***Figure S6:*** *Responses of the four most common species of wild-caught moths released in front of a lit window with different curtain treatments. A) Response recorded within two minutes of being released. B) Type of flight recorded, including that of moths which were inactive for the first two-minutes and then encouraged into flight. Responses are grouped by colour into those expected to have negative fitness consequences (orange) and those not (blue; Boyes* et al. *2021).*
